# Computational modeling of GABAergic inhibition dynamics to autonomously generate epileptic seizures

**DOI:** 10.64898/2026.12.22.775996

**Authors:** Camilla Nouveau, Vincent Magloire, Elif Köksal-Ersöz

## Abstract

Seizure onset results from a shift in the balance between excitation and inhibition, driven in part by a failure of GABAergic inhibition. However, the mechanisms by which inhibitory failure triggers the transition from normal background activity to ictal states remain poorly understood. We build on one of the most well-established neural mass model (NMM), which couples an excitatory pyramidal neuron population with two GABAergic interneuron subpopulations: parvalbumine-positive (PV+) interneurons, providing fast somatic inhibition, and somatostatin-positive (SOM+) ones, providing slow dendritic inhibition. Using bifurcation analysis, we show that distinct dynamical regimes, including interictal, ictal and resting states, occupy well-separated regions of GABAergic inhibition parameter space. This raises a central question: can transitions between these regimes arise autonomously from variations in GABAergic inhibition? To investigate this, we extend the conventional NMM by introducing a subsystem in which the synaptic gains of PV+ and SOM+ cell populations evolve autonomously over time, mimicking changes in GABAergic inhibition. We show that these variations can lead to spontaneous transitions to ictal states, with a rapid drop in the synaptic gain of SOM+ interneurons emerging as a key candidate for seizure onset. The resulting seizure duration depends on the parameters of the slow subsystem. Moreover, we discuss the potential of the slow-fast dynamics of the subsystem to reproduce different types of seizure onset through appropriate tuning of its parameters. Finally, constant perturbations of the slow variables shorten or lengthen seizures depending on their sign, but cannot reproduce the timing-dependent, interneuron-specific effects of delayed optogenetic stimulation observed experimentally. Our approach provides a framework for generating hypotheses about how changes in PV+ and SOM+ GABAergic inhibition control seizure onset. This model can then be refined and validated against experimental recordings.

## 1 Introduction

Epilepsy is a neurological disorder characterized by recurrent and unpredictable seizures that can last several minutes [1]. Epilepsy affects approximately 1% of the population worldwide, making it one of the most common neurological disorders [2]. Among epileptic patients, 30% are pharmacoresistant [2], despite the introduction of more than 15 new anti-seizure drugs in the past 30 years [3]. This highlights the need for new approaches to understand the mechanisms underlying seizure generation.

Multiple studies have investigated the transition from healthy to pathological epileptic regimes, both from the experimental [4–6] and computational modeling [7–10] perspectives. Strong evidence suggests that the key trigger for seizure onset is a failure of inhibition [4, 11–14] which can arise from multiple mechanisms, including GABA release failure [6, 15–18], disruptions in potassium [19–22], and chloride [23–26] homeostasis, as well as hyperactivation and synchronisation of GABAergic network [27–29]. However, which of these mechanisms dominates in vivo, and how they interact, remains unresolved. Because computational models can isolate and manipulate each candidate mechanism individually, they offer a unique opportunity to disentangle them. In particular, Wendling et al. [7] developed a neural mass model (NMM) that has become one of the most well-established frameworks for temporal lobe epilepsy (TLE). It couples an excitatory pyramidal neuron population with two GABAergic interneuron subpopulations with different synaptic time constants: parvalbumine-positive (PV+) and somatostatin-positive (SOM+) interneurons, which provide fast somatic and slow dendritic inhibition, respectively. Distinguishing between these two inhibitory populations allows the model to reproduce low-voltage fast activity (LVFA) observed before the tonic phase of an epileptic seizure. It also reproduces realistic interictal to ictal transitions by varying the inhibitory synaptic gains of GABAergic interneurons. However, because these shifts had to be imposed externally, spontaneous seizure onset did not emerge from the model’s intrinsic dynamics.

In the present work, we build on [7] and aim to fill this gap. We use bifurcation analysis to characterize the GABAergic inhibition parameter space and, in particular, identify seizure-permissive regions. Then, we extend the model by introducing a slow subsystem in which the synaptic gains of PV+ and SOM+ populations evolve autonomously over time. These equations allow us to mimic changes in GABAergic inhibition and therefore identify candidate mechanisms by which the inhibitory landscape drifts toward seizure-permissive states. Finally, we examined how seizure duration changes when the slow subsystem is perturbed at seizure onset or after a delay and compared the resulting trends with the experimental results of [30].

Our framework is phenomenological, in the spirit of models such as the Epileptor [8] that generate autonomous seizure transitions through interactions between fast and abstract slow variables. It is also consistent with the view of seizure emergence as a critical transition, in which a slow variable progressively destabilizes the interictal state until the system shifts to the ictal state [31]. In our approach, we tie each abstract variable to population-specific GABAergic inhibition. This provides a more direct link to experimental observables. Our results show that such variations in GABAergic inhibition can drive spontaneous transitions to ictal states and determine key characteristics of seizures such as their duration.

## 2 Methods

### 2.1 Choice of the model

Computational modeling of epileptic activity focuses on different biological scales, namely microscopic, mesoscopic, and macroscopic levels. This allows to integrate insights from molecular mechanisms to clinical phenomena [32, 33].

Here, we investigate the collective behaviour of neuronal populations at the transition from healthy to ictal states. To compare our simulation results with experimental data such as local field potentials (LFPs), we work at the mesoscale level. For this, we use an NMM of the Lopes da Silva and Jansen-Rit type [34, 35]. In this type of model, each neuronal population is characterized by its averaged activity rather than by the behaviour of individual neurons. The dynamical variables are the mean post-synaptic potentials (PSPs) generated by synaptic interactions between populations, so that the population dynamics collapse into a small number of ordinary differential equations, regardless of how many cells it contains. This yields a low-dimensional system with few lumped parameters that is both computationally cheap and analytically tractable, for instance through bifurcation analysis.

Since the variables are synaptic potentials, the model output, which is the total synaptic input received by the pyramidal population, can be used as a proxy for the LFP [36]. While most parameters are inherited from previous pioneering works by Freeman [37] and Lopes da Silva [34], based largely on olfactory and cortical data, others were later tuned to reproduce hippocampal recordings [7]. Such models can produce LFP-like activity resembling experimental recordings and generate hypotheses that can be tested experimentally [7]. NMMs have since been widely applied to pathophysiological dynamics, including Parkinson’s disease [38, 39] and, notably, epilepsy [7, 9, 40].

The NMM proposed by Jansen and Rit [35] describes a cortical column coupling pyramidal cells with excitatory and inhibitory interneurons. It was extended in [7] to distinguish between two populations of GABAergic interneurons, namely PV+ and SOM+ interneurons. These two populations of interneurons respectively provide fast somatic inhibition and slow dendritic inhibition. This extended model was developed to reproduce the main types of hippocampal depth-EEG activity in TLE. For each population, the simulated average PSP is characterized by two functions:

1. the wave-to-pulse function (W2P) (Fig. 1**A**): allows to transform the mean input signal received by a population into its mean firing rate. It is a non-linear function *S*(·), precisely a sigmoid. This choice reflects two main properties of neuronal populations: the presence of a firing threshold and the saturation of the firing rate at strong depolarization. In our case, for all populations we use [7]:

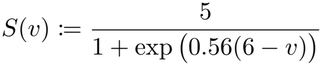
2. the pulse-to-wave function (P2W) (Fig. 1**B**): allows to transform the incoming mean firing rate of a population into its mean PSP. It is a linear, second-order transformation that describes the temporal response of a population to synaptic inputs. Biologically, it approximates the temporal summation of synaptic currents at the population level, with its gain and time constant determining the amplitude and temporal dynamics of the resulting PSP. It is given by:

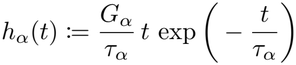

for *α* ∈ {*PYR, SOM, PV*}, where *G*_*α*_ and *τ*_*α*_ respectively represent the synaptic gain and time constant of the population.

**Figure 1:**
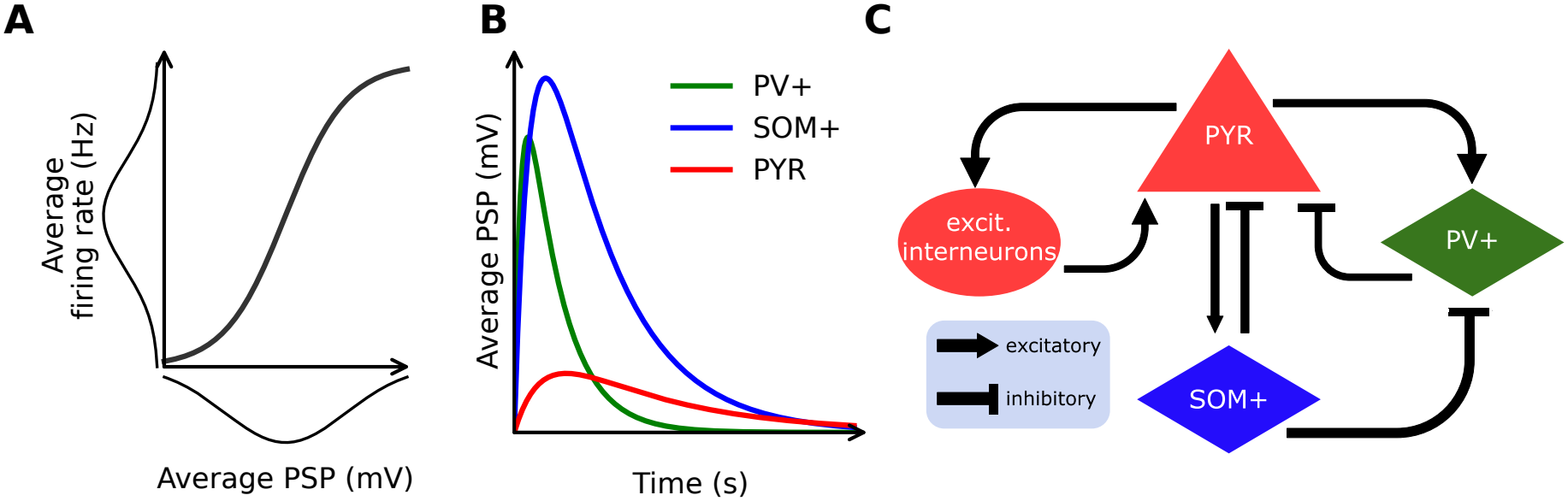
**A.** Wave-to-pulse sigmoid transformation, relating the mean input potential to the mean firing rate. The same sigmoid function is used for all three populations in this first approach. **B**. Pulse-to-wave transformations for the three neuronal populations: PYR (in red), PV+ (in green) and SOM+ (in blue) cells. Their amplitude and temporal decay are respectively determined by the population-specific synaptic gain *G*_*α*_ and time constant *τ*_*α*_, for *α* ∈ {*PYR, SOM, PV*}. **C**. Schematic representation of the NMM introduced in [7]. The pyramidal cell population (PYR, in red) receives excitatory input from excitatory interneurons (excit. interneurons, in red) and inhibitory inputs from PV+ (in green) and SOM+ (in blue) interneuron populations. PYR provides excitatory feedback to these populations, while SOM+ cells additionally exert inhibitory input onto PV+ cells.

The model in [7] reads as follows:

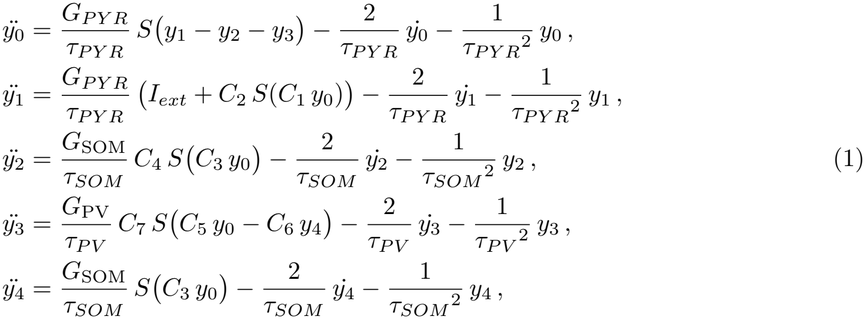

where the variables outputs of the model, *y*_*i*_, *i* = 0, …, 4, represent the averaged PSPs generated at the level of the different neuronal populations involved. More precisely, *y*_0_ is generated at the level of the pyramidal neurons, *y*_1_ of the subpopulation of excitatory neurons, *y*_2_ of SOM+ interneurons, *y*_3_ of PV+ interneurons and, finally, *y*_4_ of the subpopulation of SOM+ interneurons. The non-negative coefficients *C*_*i*_, *i* = 1, …, 7 represent the average number of synaptic contacts from a population to another one. The parameters *G*_*PYR*_, *G*_SOM_ and *G*_PV_ respectively represent the synaptic gains of the pyramidal, SOM+ and PV+ populations, i.e. how strongly the neural population responds to its synaptic inputs. The positive parameters *τ*_*PYR*_, *τ*_*SOM*_ and *τ*_*PV*_ are the synaptic time constants for each population. Considering different timescales for the populations involved introduces multi-timescale dynamics to the system, as investigated in [9]. Finally, the external cortical input *I*_*ext*_ is a Gaussian noise with mean *µ* and variance *σ*, i.e. *I*_*ext*_ ∼ *N* (*µ, σ*^2^). We use as a proxy for the LFP the difference between excitatory and inhibitory inputs received by the pyramidal population, i.e. *LFP* ∼ *y*_1_ − *y*_2_ − *y*_3_.

As done in [9, 41], we can easily observe that the variables *y*_2_ and *y*_4_ are equivalent, by rescaling *y*_4_ by the coefficient *C*_4_. Therefore, we can reduce the dimension of the system by removing the equation for *y*_4_, absorbing the connectivity coefficients *C*_*i*_, *i* = 1, …, 7 into the state variables. Moreover, introducing auxiliary variables for the second order differential equations, the system can be rewritten in this equivalent form:

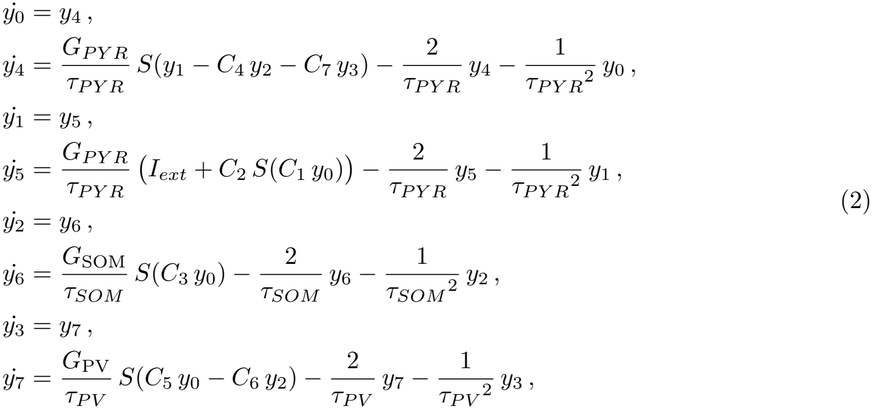

as a system of 8 first-order differential equations. This equivalent form allows for an easier numerical analysis of the model and is more convenient for bifurcation analysis, to which we will refer in Section 3. A schematic representation of the model is provided in Fig. 1**C**.

### 2.2 Model extension

The work of Wendling et al. [7] investigates the role of slow and fast inhibition in seizure generation, respectively mediated by SOM+ and PV+ interneurons. Their results suggest that the transition from interictal to ictal activity may arise from an impairment in slow dendritic inhibition, while its restoration, together with a deficit in fast somatic inhibition, can return the activity to a “normal” state. These transitions, however, were achieved by manually varying the two populations’ synaptic gains (*G*_SOM_, *G*_PV_), and therefore had to be imposed externally rather than generated by the model itself. We address this limitation by making the transition autonomous: the synaptic gains are no longer static parameters but time varying quantities. Specifically, we extend the NMM of (2) by adding a two dimensional slow subsystem governing the temporal evolution of SOM+ and PV+ synaptic gains. This choice allows to mimic slow variations in GABAergic inhibition.

The extended NMM is as follows:

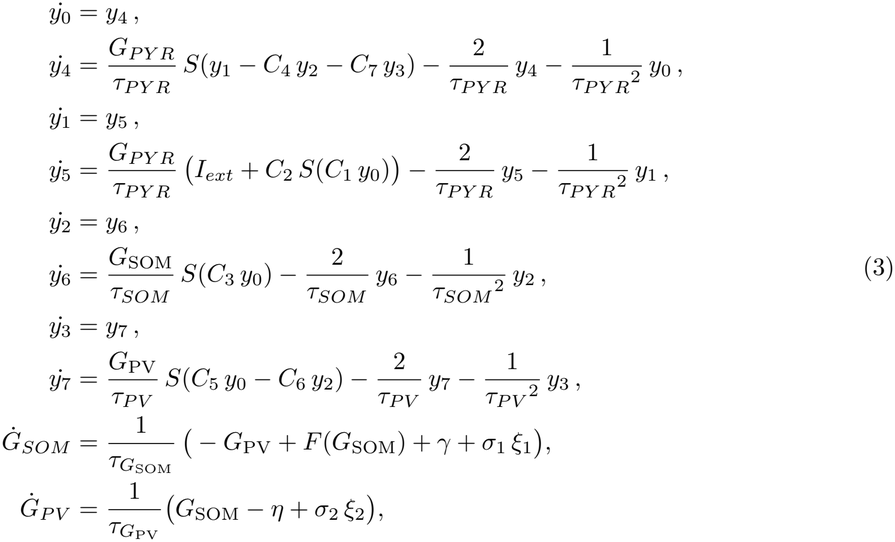

where the nonlinear feedback *F* is defined as a smooth interpolation between two cubic functions:

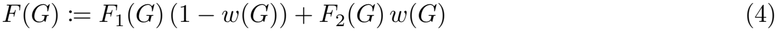

with *w*(*·*) being a sigmoid and *F*_1_(*·*) and *F*_2_(*·*) being the cubic functions. This form was chosen to produce the desired nullcline shape allowing oscillatory dynamics in the slow subsystem. The parameters 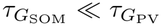 control the timescale separation between the time evolution of *G*_SOM_ and *G*_PV_. The parameter *γ* shifts vertically the nullcline of the *G*_SOM_ dynamics, while *η* acts as a threshold for *G*_SOM_, shifting horizontally the nullcline of the *G*_PV_ dynamics. Therefore, varying the parameter *η* changes the position of the unique equilibrium point of the slow subsystem governing the dynamics of the two synaptic gains. As the equilibrium moves in the phase space, it crosses a Hopf bifurcation, leading to a change in its stability and the possible emergence of oscillatory dynamics (see Section 3.2). Finally, *ξ*_1_ and *ξ*_2_ are independent standard Gaussian noises, i.e. *ξ*_1_, *ξ*_2_ ∼ *N*(0, 1).

In our simulations, we used the parameter values listed in Table 1. Most of them are the standard values from the literature [7, 35]. The parameters of the slow subsystem that do not appear in the table are varied systematically in the analysis. Their ranges are specified in Section 3.2.

**Table 1:**
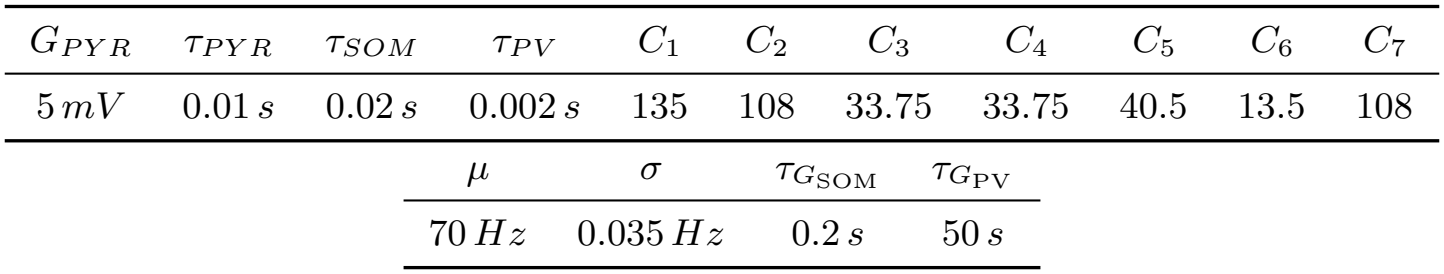
Model parameters held fixed in all simulations unless noted. Slow-subsystem parameters are varied systematically across sections and are therefore omitted here (see Section 3.2).

| *G*<sub>*PYR*</sub> | *τ*<sub>*PYR*</sub> | *τ*<sub>*SOM*</sub> | *τ*<sub>*PV*</sub> | *C*<sub>1</sub> | *C*<sub>2</sub> | *C*<sub>3</sub> | *C*<sub>4</sub> | *C*<sub>5</sub> | *C*<sub>6</sub> | *C*<sub>7</sub> |
|---|---|---|---|---|---|---|---|---|---|---|
| 5 *mV* | 0.01 *s* | 0.02 *s* | 0.002 *s* | 135 | 108 | 33.75 | 33.75 | 40.5 | 13.5 | 108 |
| *μ* | *σ* | *τ*<sub>*G*<sub>SOM</sub></sub> | *τ*<sub>*G*<sub>PV</sub></sub> |  |  |  |  |  |  |  |
| 70 *Hz* | 0.035 *Hz* | 0.2 *s* | 50 *s* |  |  |  |  |  |  |  |

Stochastic differential equations were numerically solved using Euler-Maruyama method, using a step size equal to 10^−3^*s*. This step size was chosen to ensure numerical stability. The model (2) and its extended version (3) were implemented in Python. Bifurcation analysis was performed using XPPaut [42].

## 3 Results

### 3.1 Analysis of the fast subsystem

We first analyze the subsystem in (2) for fixed values of *G*_SOM_ and *G*_PV_, as in [7]. This allows us to characterize the dynamics of the fast subsystem through bifurcation analysis with respect to the parameters *G*_SOM_ and *G*_PV_. For each pair (*G*_SOM_, *G*_PV_) in the range −50 ≤ *G*_SOM_ ≤ 70 and 0 ≤ *G*_PV_ ≤ 100, we simulate the model with stochastic excitatory input *I*_*ext*_ ∼ *N*(*µ, σ*^2^) and compute the power spectral density (PSD) of the LFP. Each PSD is compared with a reference PSD obtained from simulations in which the model output reflects only background activity, i.e. irregular fluctuations driven by Gaussian noise and which shows a smooth spectrum with no distinct spectral peaks. If the PSD of the LFP does not differ significantly from this reference, the signal is classified as background activity. Otherwise, the LFP contains additional structure, such as sporadic or recurrent spikes or sustained oscillations, which appears as one or more peaks in the PSD. In this case, the signal is classified as non-background activity. For these signals, the characteristic frequency is estimated from the most prominent spectral peak identified relative to the background reference. The resulting frequencies are displayed as a frequency map in Fig. 2**A**. In agreement with [7], who explored a reduced parameter space, the map reveals distinct dynamical regimes in the (*G*_SOM_, *G*_PV_) plane.

**Figure 2:**
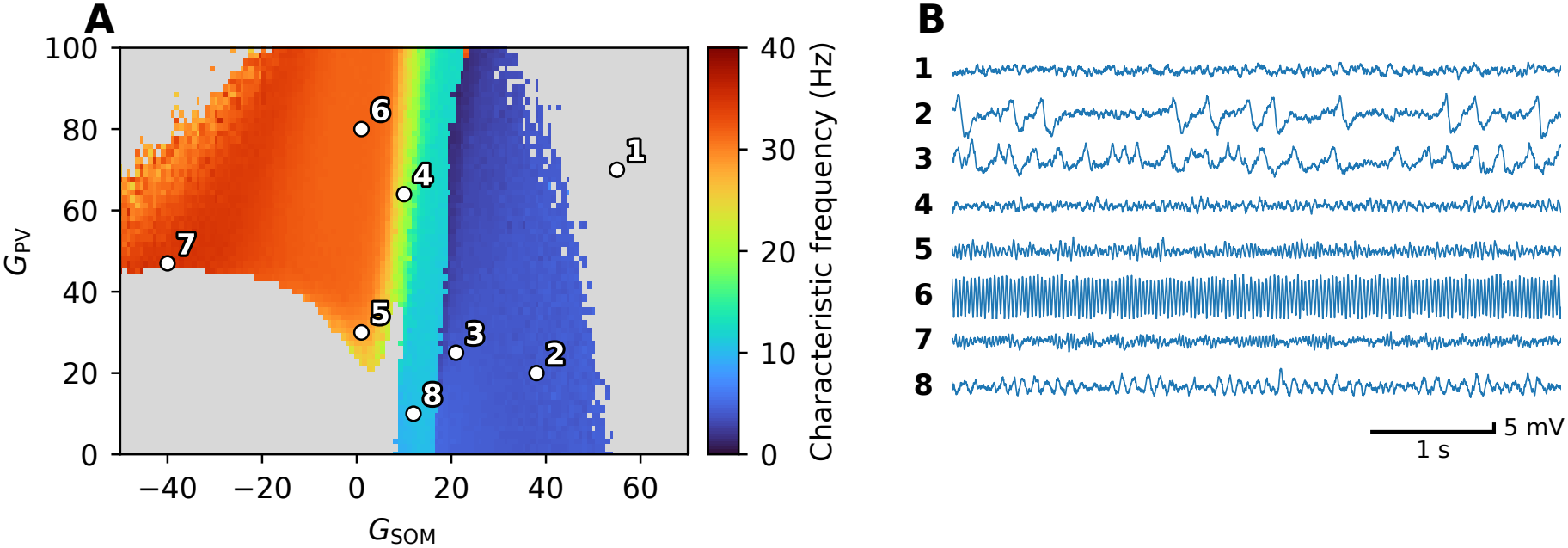
**A.** Characteristic frequency map of simulated LFP obtained using different pairs of parameters (*G*_SOM_, *G*_PV_), −50 ≤ *G*_SOM_ ≤ 70 and 0 ≤ *G*_PV_ ≤ 100. The grey region corresponds to the LFP signals classified as background noise activity. **B**. Plot of 5 seconds LFP simulations for the labeled pairs (*G*_SOM_, *G*_PV_) in Fig. 2**A**, in order: (55, 70), (38, 20), (21, 25), (10, 64), (1, 30), (1, 80), (−40, 47) and (12, 14).

For completeness, Fig. 2**B** shows the types of activity the model produces for different pairs (*G*_SOM_, *G*_PV_), similar to depth-EEG signals recorded during interictal and ictal periods (Fig. 3 in [7]). Normal background activity (Fig. 2**B**1) and sporadic spikes (Fig. 2**B**2) are observed in interictal periods. Sustained discharge of spikes (Fig. 2**B**3) and slow rhythmic activity (Fig. 2**B**4) are usually observed at seizure onset or during the seizure. Rapid low-amplitude discharges (Fig. 2**B**5 and 7) occur at seizure onset and persist until quasi-sinusoidal activity emerges (Fig. 2**B**8). This seizure onset is the most common one observed in epileptic patients [43]. Panels 5 to 7 are taken from the same region of the parameter space and all oscillate at a similar fast frequency (≈ 30 Hz), but they differ in amplitude. The discharges in panels 5 and 7 have low amplitude, whereas those in panel 6 have a much larger amplitude. In particular, the amplitude of the rapid discharges increases with *G*_PV_ (Fig. 2**B**5 and 6).

**Figure 3:**
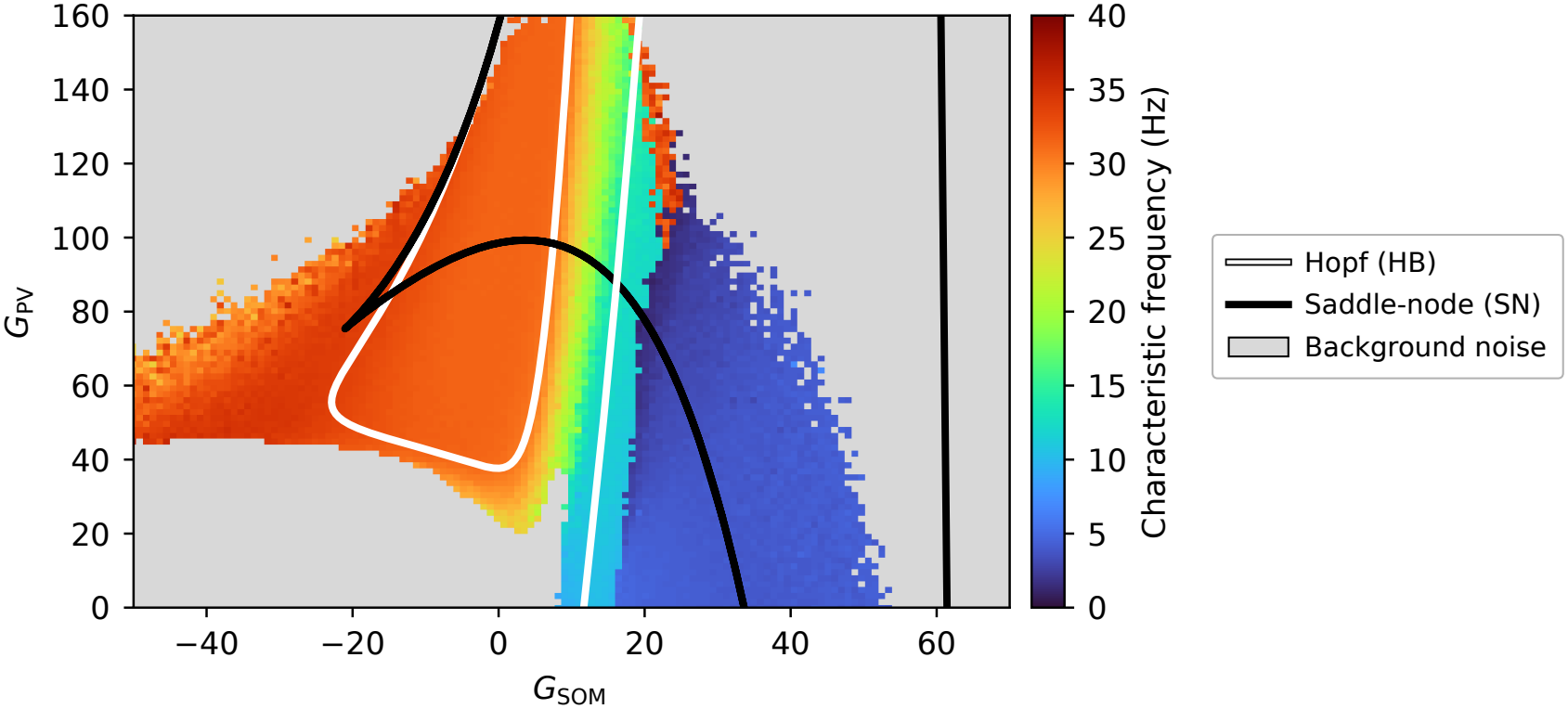
Codimension-2 bifurcation diagram of the fast subsystem given by (2) superposed on the frequency map in Fig. 2**A.** Here, the diagram is extended to 0 ≤ *G*_PV_ ≤ 160 to show the BT bifurcation point at (*G*_SOM_, *G*_PV_) ≈ (0, 150). Two types of bifurcation curves are identified: HB (white) and SN (black). The high-frequency region largely overlaps with the parameter region enclosed by the Hopf branches, that exists only for values of *G*_PV_ ≳ 38.

To relate the regimes in the frequency map to bifurcations, we performed a codimension-2 bifurcation analysis of the deterministic model, replacing the external Gaussian input with a constant drive *I*_*ext*_ ≡ *µ* = 70. The resulting curves are superposed on the frequency map in Fig. 3, with the diagram extended to 0 ≤ *G*_PV_ ≤ 160, so that the global organisation of the curves becomes visible; all subsequent analysis is confined to 0 ≤ *G*_PV_ ≤ 100. With increasing *G*_PV_, the upper branch of the Hopf curve approaches the saddle-node curve tangentially, the two curves merging at *G*_PV_ ≈ 150, consistent with a Bogdanov-Takens (BT) point at (*G*_SOM_, *G*_PV_) ≈ (0, 150). Within the retained range, two families of curves appear: Hopf bifurcations (HB), at which the stability of an equilibrium changes, and saddle-node birfurcations (SN), at which the number of equilibria changes. Apart from the SN branch at *G*_SOM_ ≈ 61, the curves’ positions depend on *G*_PV_. Notably, the high-frequency region largely overlaps with the region enclosed by the HB, yet these bifurcations are absent for *G*_PV_ ≲ 38. In that range, equilibria exist only for positive *G*_SOM_ and, depending on their number, they are associated with quasi-sinusoidal activity or with the onset of sustained or sporadic spikes. This will be explained more in details in the following. Under stochastic input, however, the system can still generate fast oscillations for *G*_PV_ ≲ 38.

We performed one-dimensional bifurcation analysis with respect to *G*_SOM_ at two values of *G*_PV_ chosen from the codimension-2 diagram, *G*_PV_ = 25 and *G*_PV_ = 90, and compared the resulting diagrams. At *G*_PV_ = 90 the high-frequency regime lies at *G*_SOM_ < 0, a region that, to our knowledge, has not previously been analysed this way. The resulting diagrams are shown in Fig. 4.

**Figure 4:**
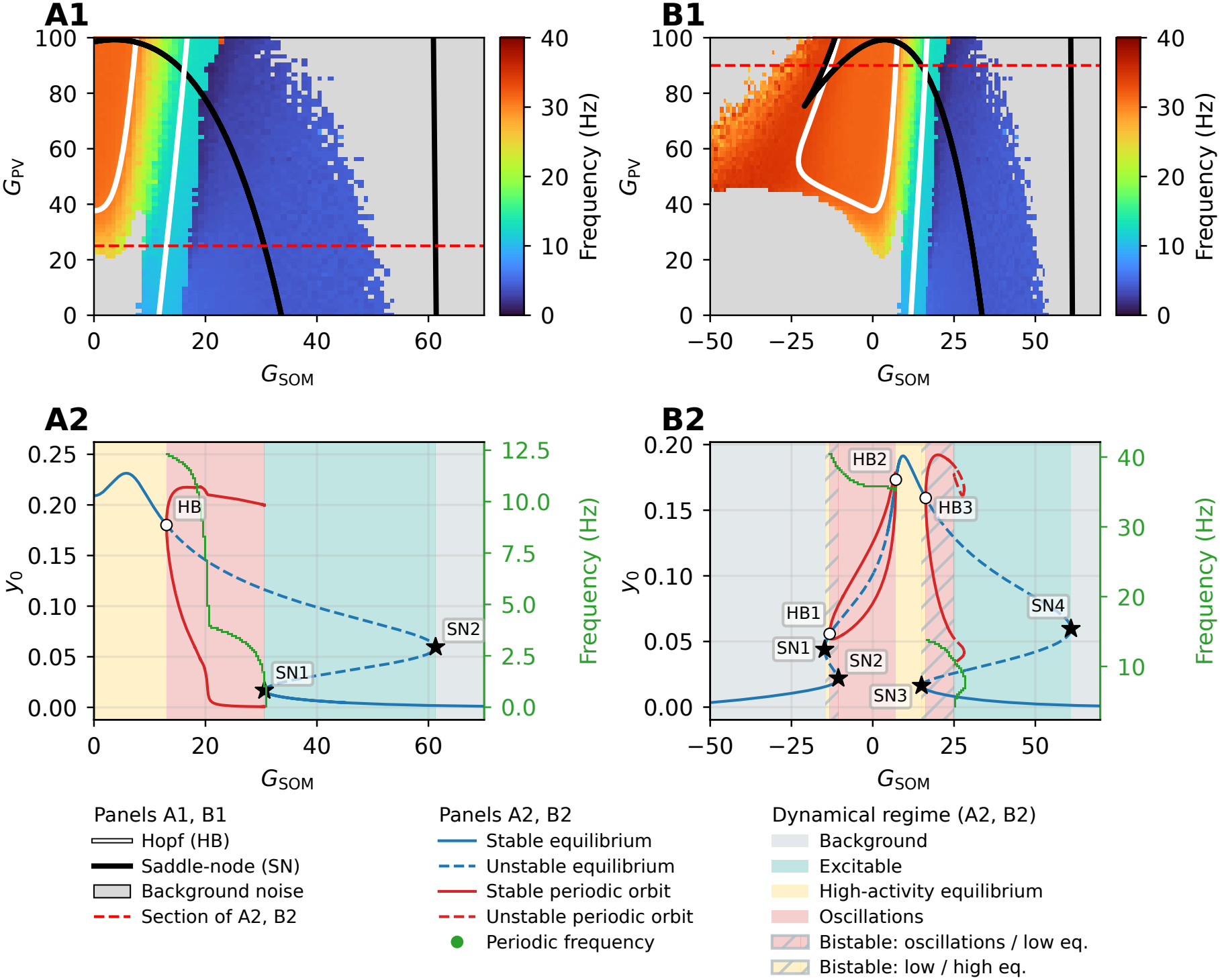
**A1.** Codimension-2 bifurcation diagram of (2) superposed on the frequency map in Fig 2. The red dotted line indicates the fixed value of *G*_PV_ used for the investigation, that is *G*_PV_ = 25. Since no bifurcation occur for negative values of *G*_SOM_ when *G*_PV_ = 25, its range has been restricted to only positive values, i.e. 0 ≤ *G*_SOM_ ≤ 70. **A2**. One-dimensional bifurcation diagram obtained with *G*_PV_ = 25, for 0 ≤ *G*_SOM_ ≤ 70. HBs are labeled with white dots, while SNs with black stars. Full lines corresponds to stable equilibria, while dotted lines to unstable ones. In red are represented the periodic orbits and their periodic frequency is represented in green. The different types of regimes are represented with different background colors: *background* in grey, *excitable* in blue, *high activity equilibrium* in yellow, *oscillatory* in pink, while *bistability* is represented with dashed blue lines. **B**. Same analysis with *G*_PV_ = 90, for −50 ≤ *G*_SOM_ ≤ 70.

To compare the two diagrams, we classify the *G*_SOM_ intervals by the set of stable attractors of the deterministic system and by the behavior they produce under noisy input. We distinguish six regimes. In the *background* regime (grey background in Fig. 4**A**2 and **B**2), the only attractor is the low-activity equilibrium. Therefore, noise produces only small fluctuations around it (Fig. 2**B**1). In the *excitable* regime (blue background in Fig. 4**A**2 and **B**2), the low-activity equilibrium is still the only attractor, but it coexists with unstable equilibria. One of them acts as a threshold. Noise can push the trajectory across it, producing large spikes followed by a return to the low-activity state (Fig. 2**B**2). The *high-activity equilibrium* and *oscillations* regimes (respectively yellow and pink backgrounds in Fig. 4**A**2 and **B**2) correspond to a single stable high-activity equilibrium and to a periodic orbit as the only attractor, respectively. Finally, the system can be *bistable* (dashed blue lines in Fig. 4**A**2 and **B**2), between a periodic orbit and the low-activity equilibrium, or between the low- and high-activity equilibria. This bistability is potentially relevant from a clinical perspective, since it suggests that the same configuration of GABAergic inhibition could support either normal or ictal activity depending on initial conditions or noise, consistent with the unpredictable nature of seizure onset.

Starting with the diagram obtained for *G*_PV_ = 25 (Fig. 4**A**1-2), for *G*_SOM_ ≈ 0, the only attractor is a high-activity equilibrium, and the model produces LVFA (Fig. 2**B**5 and 7) under noisy inputs. This equilibrium point loses stability through an HB at *G*_SOM_ ≈ 13, giving rise to a branch of stable periodic orbits. Along it, the oscillations grow quickly: the minimum of *y*_0_ approaches 0 while the maximum stays near 0.2, a large-amplitude regime associated with spikes. Concurrently, the frequency decreases from 12 to 0 Hz, first a slow quasi-sinusoidal activity phase (Fig. 2**B**8), then sustained spike discharges (Fig. 2**B**3) that can be observed in real LFP recordings. Over this interval, the equilibrium remains the only one and is unstable, so the system is in the oscillatory regime. The branch of stable periodic orbits persists up to *G*_SOM_ ≈ 30, close to the saddle-node bifurcation SN1, where it disappears. At SN1, a pair of equilibria is created: a stable one with *y*_0_ close to zero and an unstable one. Between SN1 and SN2 (reached for *G*_SOM_ ≈ 61), the low-activity equilibrium is the only attractor, but it coexists with two unstable equilibria. The system is therefore excitable and under noisy input it produces sporadic spikes (Fig. 2**B**2). SN2 involves only unstable equilibria and does not change the attractors, but beyond it no threshold remains, and the system is in the background regime (Fig. 2**B**1). Overall, at *G*_PV_ = 25 the system goes through a single sequence of regimes as *G*_SOM_ increases (high-activity equilibrium, oscillations, excitable, background) and no two attractors ever coexist.

The diagram for *G*_PV_ = 90 (Fig. 4**B**1-2) is richer, unfolding partly at negative *G*_SOM_. For *G*_SOM_ ≲ −14.5, the system is in the background regime; at the fold SN1 (*G*_SOM_ ≈ −14.5) a stable high-activity equilibrium appears together with an unstable one, making low and high activity coexist as attractors. The high-activity equilibrium loses stability at the Hopf bifurcation HB1 (*G*_SOM_ ≈ −13.5), from which a branch of stable periodic orbits emerges. Its frequency stays between approximately 34 and 40 Hz, corresponding to gamma-like ictal activity (Fig. 2**B**6). Between HB1 and SN2 (*G*_SOM_ ≈ −10.5), these oscillations coexist with the stable low-activity equilibrium, so background-like and oscillatory states are both attracting. Beyond SN2, the low-activity branch vanishes, and the periodic orbit is the sole attractor. Near *G*_SOM_ ≈ 7, the periodic orbit branch terminates at HB2, where the upper equilibrium regains stability, and the system returns to the high-activity equilibrium regime. At SN3 (*G*_SOM_ ≈ 15), a stable low-activity equilibrium reappears, so the system becomes bistable between the two equilibria until the upper one is destabilized at HB3 (*G*_SOM_ ≈ 16.3). A second branch of periodic orbits emerges at HB3, coexisting with the low-activity equilibrium; its frequency decreases from 12 to 0 Hz, as in the previous case. This branch loses stability through a fold of periodic orbits around *G*_SOM_ ≈ 25–28. Thereafter, the low-activity equilibrium is the only attractor, alongside unstable equilibria, so the system is again excitable, until SN4 (*G*_SOM_ ≈ 61), beyond which it is back in the background regime.

Comparing the two diagrams reveals three main differences. First, increasing *G*_PV_ from 25 to 90 extends the oscillatory regime to negative *G*_SOM_ and replaces a single Hopf bifurcation with several, consistent with the high-frequency region of the frequency map in Fig. 3. Second, the SN at *G*_SOM_ ≈ 61 (SN2 at *G*_PV_ = 25 and SN4 at *G*_PV_ = 90) is essentially unchanged, in agreement with this branch being *G*_PV_-independent in the codimension-2 diagram; by contrast, the other saddle-node moves from *G*_SOM_ ≈ 30 (SN1 at *G*_PV_ = 25) to *G*_SOM_ ≈ 15 (SN3 at *G*_PV_ = 90). The excitable regime therefore shrinks at high *G*_PV_, part of it giving way to oscillatory and bistable behavior. Third, at *G*_PV_ = 25 every interval has a single stable attractor, whereas at *G*_PV_ = 90 two bistable regimes appear. In one of them, the oscillatory branch coexists with the low-activity equilibrium, so noise alone can switch the system between background-like and oscillatory activity. This is a candidate mechanism for the abrupt transition from background to fast, gamma-like oscillations, most commonly reported as seizure onset in stereo-EEG recordings from patients with focal epilepsy [43], occurring without any change in the parameters.

Consistent with [7, 9], the bifurcation analysis suggests that, for a fixed *G*_PV_, decreasing *G*_SOM_ from high values moves the system from the background regime to oscillatory regimes. This mimics a transition from normal (or interictal) to ictal activity. This is evidenced by decreasing *G*_SOM_ slowly in time and simulating the LFP (Fig. 5). Both for *G*_PV_ = 25 and *G*_PV_ = 90, the LFP goes from low-amplitude background activity to large-amplitude oscillations and then back to background activity, as the system crosses the regimes identified above.

**Figure 5:**
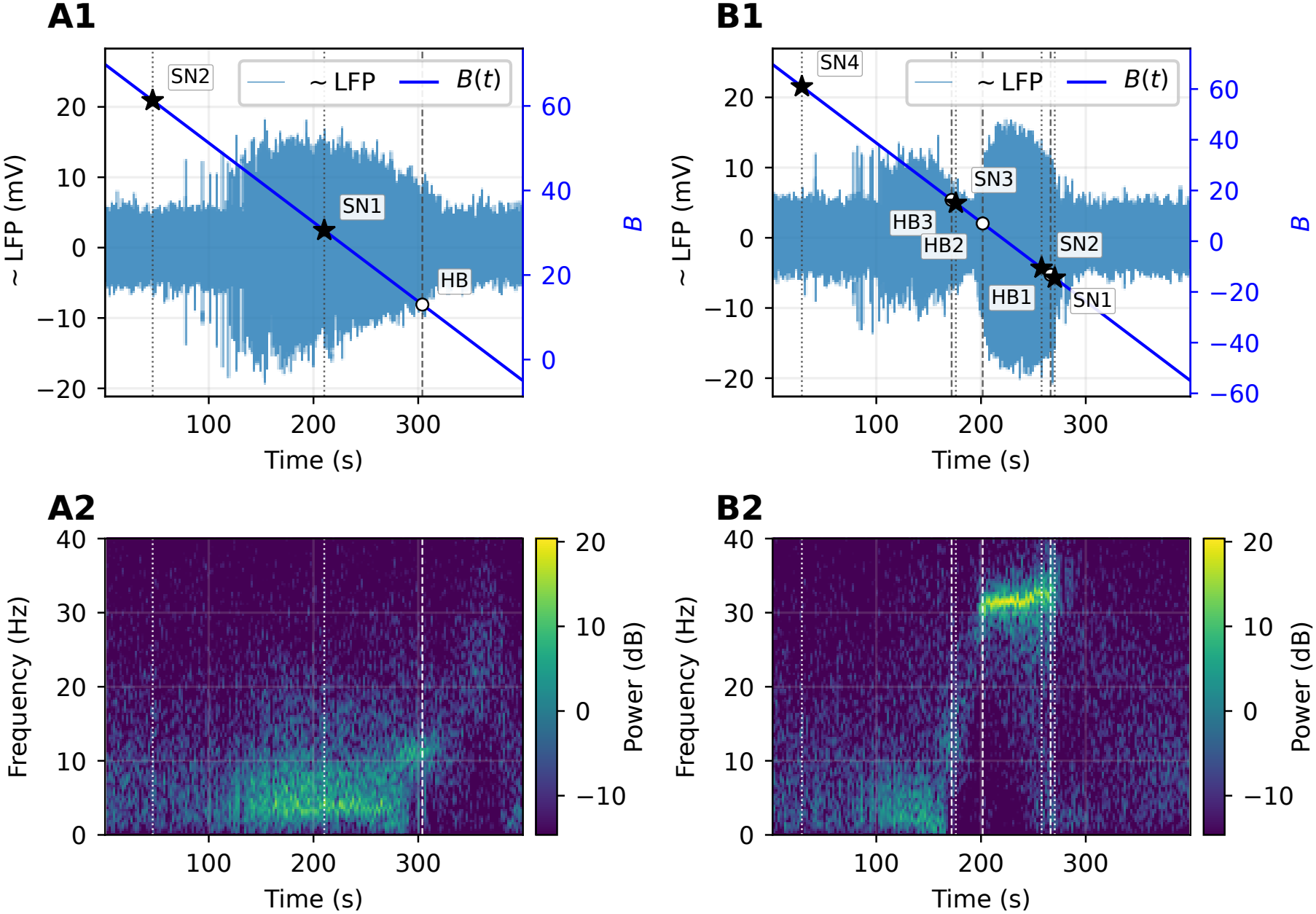
**A1.** Linear sweep on *G*_SOM_, 0 ≤ *G*_SOM_ ≤ 70, for *G*_PV_ = 25 fixed. The linear decay on *G*_SOM_ is superposed to the evolution in time of the corresponding simulated LFP. Again, HB are labeled with white dots, while SN with black stars. **A2**. Spectrogram of the simulated LFP above. **B**. Same analysis with *G*_PV_ = 90, for −50 ≤ *G*_SOM_ ≤ 70.

For *G*_PV_ = 25 (Fig. 5**A**1-2), at the noise intensity used throughout (*σ* = 0.035 Hz, cf Table 1), the first spikes appear at *G*_SOM_ ≈ 58, between SN2 and SN1 – that is, within the excitable regime, consistent with noise-driven threshold crossing discussed above. Spikes become more frequent and larger as *G*_SOM_ approaches SN1, and the spectrogram shows low-frequency power (about 3–5 Hz) set by the spike rate. Between SN1 and HB, the system oscillates: as *G*_SOM_ approaches HB, the amplitude of the oscillations decreases progressively while the frequency increases to about 12 Hz, giving quasi-sinusoidal activity. After HB, noise-driven LVFA precedes the return to background activity.

For *G*_PV_ = 90 (Fig. 5**B**1-2), with the same noise intensity, the first spikes emerge near HB3, where the dynamics change with low-amplitude fluctuations around 10–15 Hz. Sustained large-amplitude activity at about 30 Hz then appears at HB2; its high amplitude is a consequence of the large *G*_PV_. This lasts until HB1, where the system returns abruptly to background activity. The high-frequency regime is more clearly separated from the background than at *G*_PV_ = 25, consistent with the frequency map.

Together with the results of previous works [7, 9], this analysis characterizes the dynamical regimes of the fast subsystem (2), and indicates which types of orbits in the (*G*_SOM_, *G*_PV_) plane could generate autonomous transitions between healthy and ictal states.

### 3.2 Autonomous transitions to ictal state

The analysis of the fast subsystem, with *G*_SOM_ and *G*_PV_ as fixed parameters (together with previous works [7, 9]) identifies two main types of dynamical states in the (*G*_SOM_, *G*_PV_) plane: stationary and oscillatory states. The stationary state corresponds to background activity and is associated with high values of *G*_SOM_. The oscillatory state can be further divided according to the frequency. Low-frequency (4 − 12 Hz) oscillations correspond to alpha- and theta-like activity. High-frequency (approximately 30 Hz) oscillations correspond to gamma-like activity. The latter occur for lower values of *G*_SOM_ and high values of *G*_PV_. Seizure onset and termination can then be seen as transitions between these states. In stereo-EEG recordings, onset is often an abrupt transition from background activity to fast oscillations [43]. We therefore look for slow dynamics of the gains that produce abrupt jumps between the two regions, rather than a gradual drift across the plane.

A classical way to obtain such jumps is a slow-fast system whose fast variable has a cubic-like nullcline, as is the case for many two-dimensional models of neural activity, such as the Van der Pol oscillator [44], the FitzHugh-Nagumo model [45, 46], the Morris-Lecar model [47] and two-dimensional reductions of the Hodgkin-Huxley model [48–50]. If the nullcline of the slow variable is appropriately chosen, the state of the dynamical system can evolve slowly along a stable branch until it reaches a fold, then jump rapidly to the other branch. Therefore, we let the synaptic gains evolve according to the following phenomenological slow subsystem, where *G*_SOM_ is the fast variable 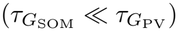 and *F* is a smooth interpolation between two cubic functions (cf. Eq. (4)):

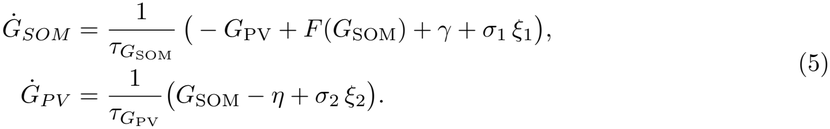

This subsystem is not derived from biophysical mechanisms. It is a minimal structure that gives abrupt, recurrent transitions between the two regions without external input.

The unique equilibrium point is given by:

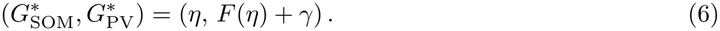

At the equilibrium point 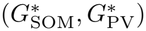, the Jacobian matrix *J* ^∗^ is given by:

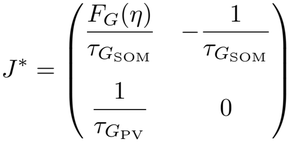

where with *F*_*G*_ we denote the derivative of F with respect to its general argument *G*. The determinant and trace of *J* ^∗^ are respectively:

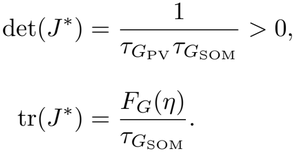

Therefore, the stability of the equilibrium is determined by the sign of *F*_*G*_(*η*). Hopf bifurcations of the slow subsystem (5) occur for *F*_*G*_(*η*) = 0. These are the points where *η* coincides with the local minimum (*η*_1_) or maximum (*η*_2_) of the *G*_SOM_-nullcline. For *η*_1_ < *η* < *η*_2_ the equilibrium is along the middle branch of the nullcline (*F*_*G*_(*η*) > 0 for *η*_1_ < *η* < *η*_2_) and is unstable, so (5) oscillates. Outside this interval the equilibrium is stable.

The simulations we show are obtained using the parameters reported in Table 1, with *γ* = 50 *mV, η* = 29 *mV, σ*_1_ = 0.05 and *σ*_2_ = 10. The smooth interpolation defined in (4) is as follows:

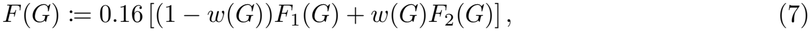

where *F*_1_ and *F*_2_ are the cubics defined by:

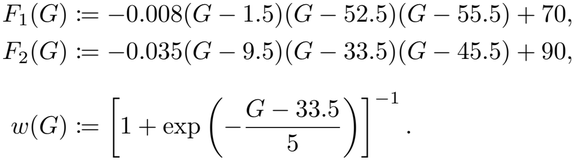

For this specific definition of *F*, the two critical points *η*_1_ and *η*_2_ are given by *η*_1_ ≈ 18.4 and *η*_2_ ≈ 41.9. Therefore, the value of *η* we chose to work with here, that is *η* = 29 ∈ [*η*_1_, *η*_2_], leads to oscillatory dynamics.

To check that our conclusions do not hinge on this particular choice of *F*, we built alternative functions by changing the roots of the cubics *F*_1_ and *F*_2_, and then retuning the leading coefficient of *F*_1_, the overall prefactor of *F* and *γ*. The roots mainly determine the positions *η*_1_ and *η*_2_ of the two folds of the *G*_SOM_-nullcline, whereas the prefactor and *γ* set the height of the folds and hence how fast *G*_PV_ sweeps along the orbit. Together, these choices determine which regions of the frequency map the orbit crosses during the ictal phase and how much *G*_PV_ travels within each. We kept the timescales 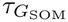 and 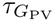 fixed, so that differences between the orbits obtained with the different choices of *F* arise from the shape and position of the nullcline alone and not from the speed of the slow dynamics. The orbit shape changes with *F*, but the qualitative picture does not. The system still produces abrupt, recurrent transitions between the stationary and fast oscillatory regions. We return to this at the end of this section.

The cubic-like shape of the *G*_SOM_-nullcline and the timescale separation 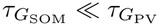 produce the fast jumps between the background and high-frequency regions. For *η* = 29 *mV*, the trajectory follows a relaxation oscillation (green orbit in Fig. 6**A**). Along the right branch of the *G*_SOM_-nullcline, the system is in the background regime where both *G*_SOM_ and *G*_PV_ slowly change, with decreasing *G*_SOM_ and increasing *G*_PV_. When the trajectory reaches the right fold of the *G*_SOM_-nullcline, i.e. *G*_SOM_ = *η*_2_, it jumps abruptly to the left branch and the system enters the high-frequency region, which corresponds to seizure onset. While the trajectory moves slowly along the left branch of the *G*_SOM_-nullcline, with *G*_SOM_ increasing and *G*_PV_ decreasing, it crosses the different regions of the frequency map for which the system undergoes tonic oscillations at different frequencies, as observed during seizures. At the left fold, i.e. *G*_SOM_ = *η*_1_, *G*_SOM_ jumps back to high values and the system returns to background activity.

**Figure 6:**
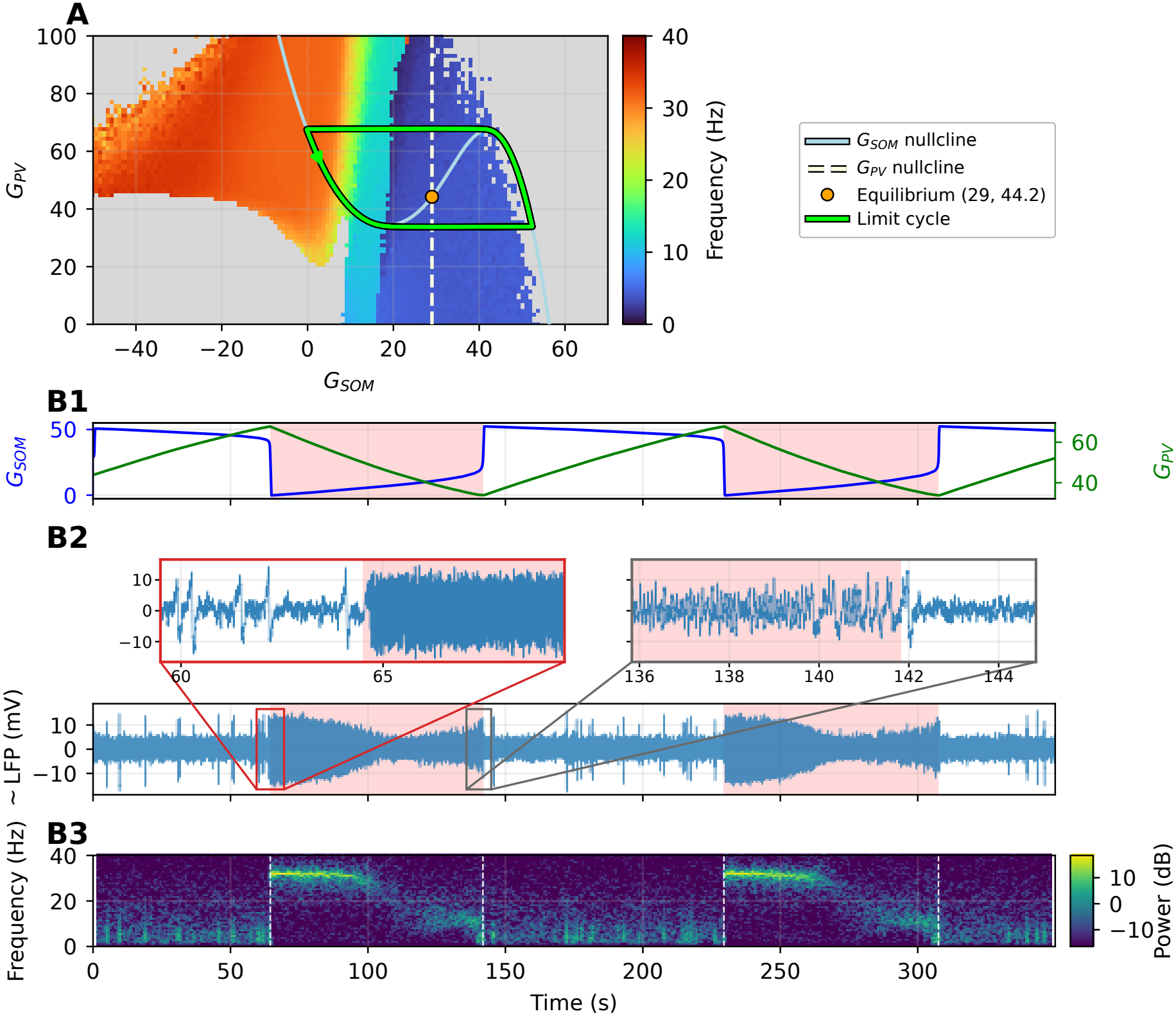
**A.** Phase plane portrait of the slow (*G*_SOM_, *G*_PV_) subsystem (5) superposed on the frequency map in Fig. 2. The *G*_SOM_-nullcline is represented in light blue, while the *G*_PV_-nullcline in light yellow. The unique equilibrium point, which is at the intersection between the two nullclines, is in orange. The limit cycle obtained when the equilibrium is unstable is plotted in green. **B1**. Evolution in time of *G*_SOM_ and *G*_PV_. The red background corresponds to ictal events. **B2**. Corresponding simulated LFP. The zoom-ins of the seizure onset and termination are reported above. **B3**. Spectrogram of the simulated LFP.

Figure 6**B** shows the time series of the full system (3) where the seizure onset (*t* ≈ 64 s) coincides with a fast drop of *G*_SOM_. In this example, the seizure onset is preceded by sporadic spikes. The switch from background to gamma-band activity occurs without intermediate patterns, since the fast drop of *G*_SOM_ crosses the intermediate regimes almost instantaneously. The frequency of the gamma-band activity (≈30 Hz) lies within the range of the LVFA commonly observed at seizure onset [43], but the amplitude is larger than that of the background, unlike in LVFA. In the model, the amplitude of fast activity increases with *G*_PV_ (Fig. 2**B**5 and 6). The orbit used here starts the seizure at high *G*_PV_ (*G*_PV_ ≈ 67). LVFA is obtained at lower *G*_PV_, precisely *G*_PV_ ≈ 30 as in [7]. Therefore, an orbit placed in that region would give an LVFA-like onset. By contrast, the termination is gradual. The spectrogram shows the dominant frequency decreasing from about 30 to 5 Hz, before returning to background activity when *G*_SOM_ jumps back up (Fig. 6**B**5). The periodic occurrence of seizures, as exemplified in Fig. 6, can correspond to *status epilepticus*. Irregular seizures are better captured by the regime where the equilibrium of (5) is stable but close to the Hopf point, hence, to the critical transition. In this configuration, noise occasionally drives the system into a seizure. This regime will be described below (Fig. 8).

Beyond this first result on autonomous transitions, the parameters of the slow-subsystem (5) control the durations of the ictal and interictal phases. In this subsystem, *G*_PV_ evolves at rate 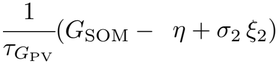, so the time spent in either phase depends on the magnitude of this term while the system dwells in it. Therefore, we examined how the seizure duration and the interictal interval depend on *η* and 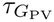, with *σ*_2_ = 0 (Fig 7). The parameter *η* places the *G*_PV_-nullcline at *G*_SOM_ = *η* without altering the *G*_SOM_-nullcline, so the distance *G*_PV_ travels in each phase is unchanged, and only its speed varies. During the ictal phase, *G*_SOM_ is small, hence *G*_SOM_ − *η* < 0 and *G*_PV_ decreases. When *η* is smaller, *G*_PV_ decreases more slowly and prolongs the seizure (Fig 7**A**). During the interictal phase, *G*_SOM_ > *η* and *G*_PV_ increases, as a smaller *η* enlarges the driving term, therefore *G*_PV_ recovers faster and the inter-seizure interval shortens (Fig 7**B**). The opposite holds for larger *η*. The parameter 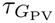, by contrast, acts through its inverse 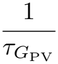, which multiplies the whole term and sets the timescale of *G*_PV_. Therefore, increasing 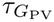 lengthens both phases.

**Figure 7:**
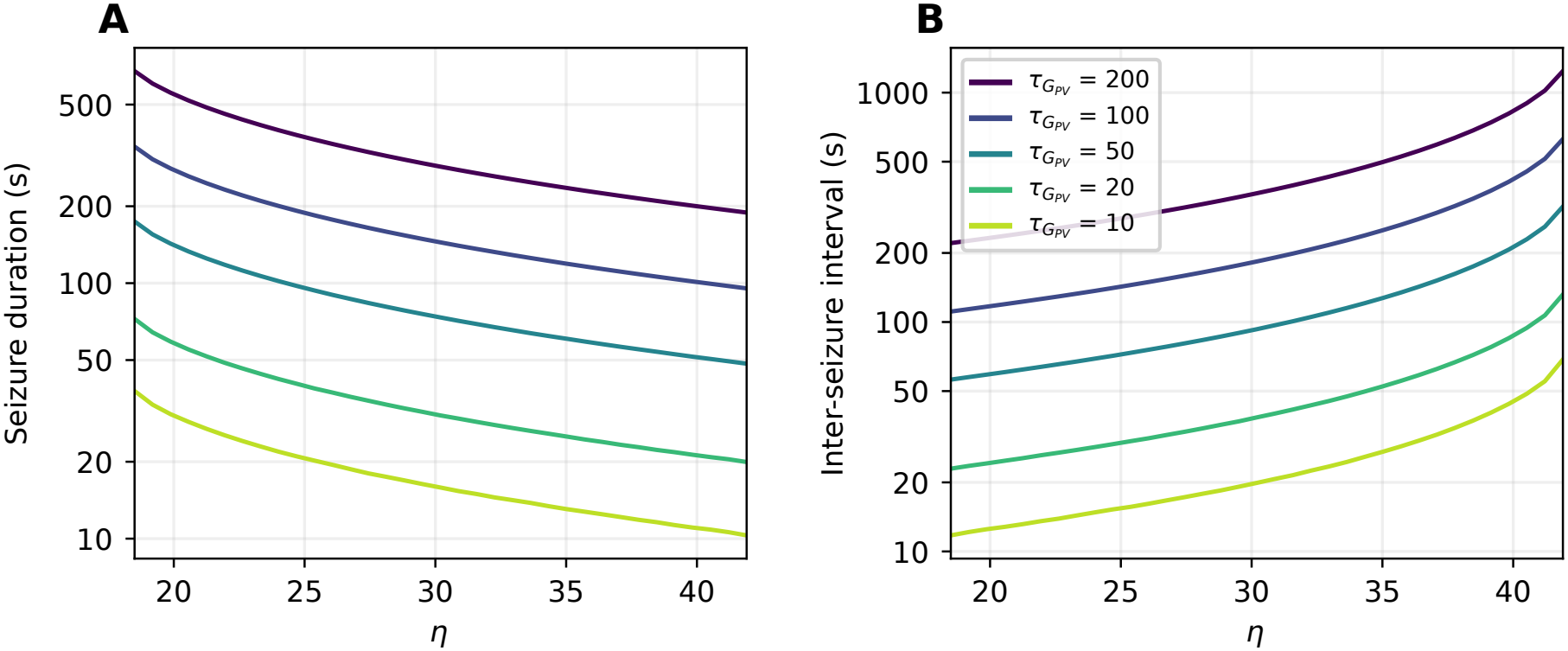
Seizure duration (**A**) and inter-seizure interval (**B**) as a function of *η* for five values of 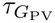 . Duration is the time between the fast drop and the fast rise of *G*_SOM_ (see Fig. 6). Both y-axes are logarithmic, since values span more than an order of magnitude. Parameter *η* ranges over (*η*_1_, *η*_2_) = (18.4, 41.9), where the slow subsystem oscillates.

**Figure 8:**
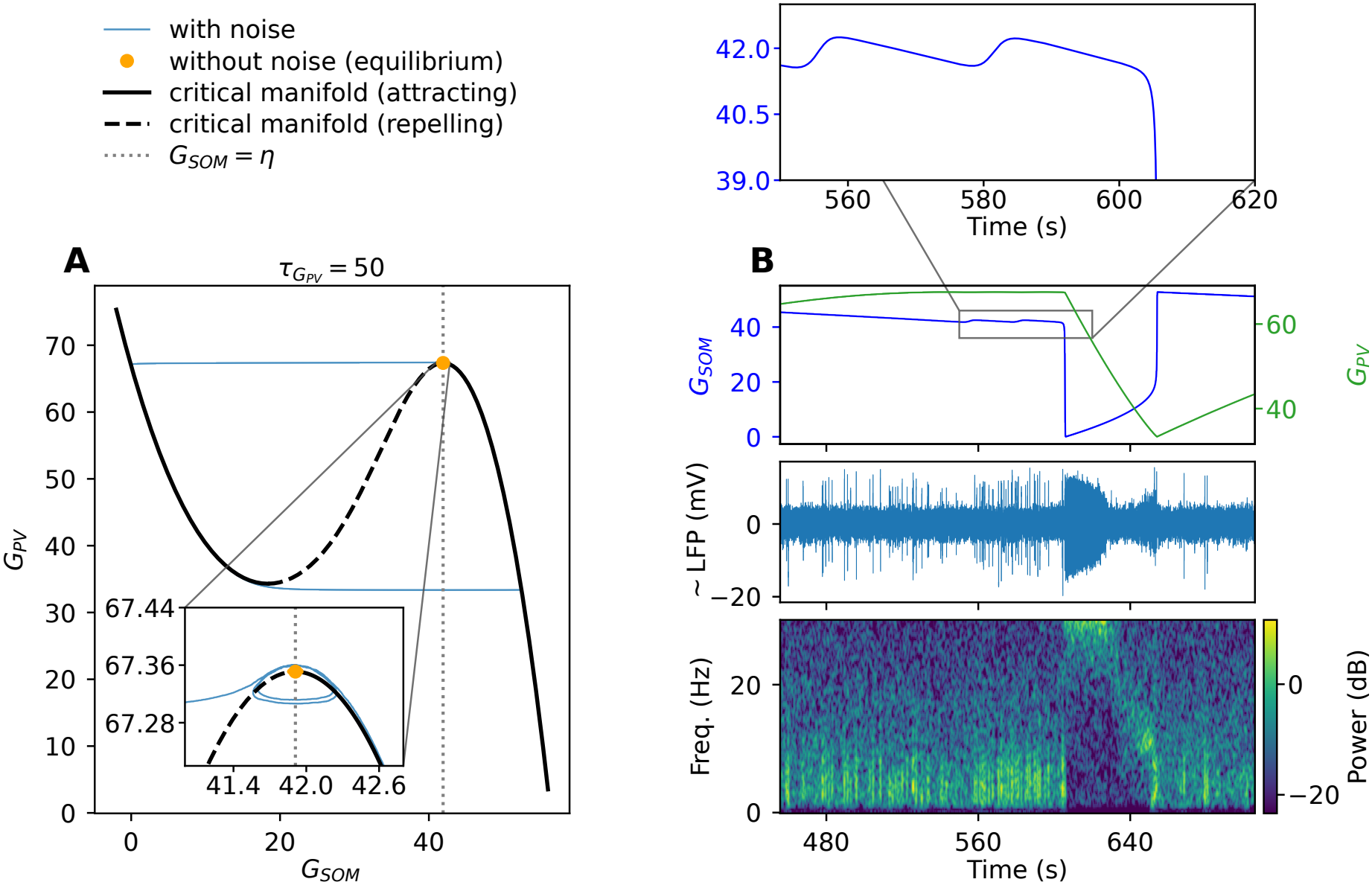
**A.** Phase plane portait of the slow (*G*_SOM_, *G*_PV_) subsystem (5) for 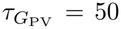, without noise (equilibrium, orange) and with *σ*_2_ = 0.03 (blue). The *G*_SOM_-nullcline is shown in black, with its repelling branch dotted. **B**. Time evolution of *G*_SOM_ and *G*_PV_ (top), simulated LFP (middle) and its spectrogram (bottom).

The parameter *η* determines the equilibrium point of the slow subsystem (5) and hence its dynamics. For our choice of *F* (Eq. (7)), *F*_*GGG*_(*η*_2_) < 0, (5) undergoes a supercritical Hopf bifurcation, followed by a canard explosion [51, 52]: within an exponentially narrow parameter window, periodic orbits of growing amplitude follow the repelling middle branch of the critical manifold for a finite time before becoming the large relaxation cycle (Fig. 6). The window’s width scales as exp(−*c/ε*), with *c* > 0 and 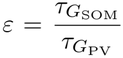. For the parameter values considered so far, 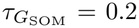 and 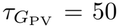 (Table 1), giving *ε* = 0.004, this window is extremely narrow. Canard trajectories determine the excitability threshold of type-II excitable systems [53], they likewise set the boundary between the interictal and seizure states in our model. Under stochastic perturbations this transition becomes irregular, since the system may follow such trajectories. For *η* ≳ *η*_2_, noise applied to the *G*_PV_ equation (*σ*_2_ = 0.03), which is equivalent to perturb the parameter *η*, sustains small fluctuations about the equilibrium along the repelling branch and occasionally pushes the trajectory across the threshold, producing the large excursion that corresponds to a seizure (Fig. 8**A**). More pronounced canards are to be expected for larger *ε*; the widest, which we could not resolve numerically, might correspond to shorter or less developed seizure-like events, as reported in [6].

Finally, for our choice of *F*, the fold (*G*_SOM_ = *η*_2_, *G*_PV_ ≈ 67) lies in the sporadic-spike region of the frequency map (Fig. 2**A**2). Accordingly, the simulated LFP shows irregular spiking between seizures. In the examples shown in Fig. 8**B**, fluctuations of *G*_SOM_ and the spike rate increase before onset. This illustrates how the proposed approach reproduces different preictal patterns, such as sustained preictal spiking followed by fast activity [43, 54], potentially arising from trajectories that cross distinct regions of the activity space. Besides, the slow subsystem can undergo an subcritial Hopf bifurcation for different choices of *F* satisfying *F*_*GGG*_(*η*_2_) > 0, which changes the dynamics near onset and therefore the simulated LFP. We leave this case for future work. The next section examines whether the slow subsystem added in (3) can serve model validation, which we test by perturbing both equations.

### 3.3 Subsystem perturbation

Magloire et al. in [30] studied closed-loop optogenetics in awake, behaving mice, with photo-activation and photo-inhibition of PV+ or SOM+ interneurons, with laser delivery timed at seizure onset or after a delay of 0.5 *s*, 2 *s* or more than 2 *s*. This design tests how the effect of activating each interneuron type depends on the stage of the seizure. When photoactivation is delivered immediately at seizure onset, activation of either population shortens the seizure. In contrast, beyond 2 *s*, SOM+ stimulation has no effect while PV+ stimulation lengthens the seizure. This paradoxical result suggests that the inhibitory efficacy of PV+ and SOM+ interneurons evolves as the seizure progresses. This timing-dependent, interneuron-specific behavior is what we aim our model to capture, so reproducing it will serve as a key validation test.

In our extended model in (3), the variables of the NMM (2) depend explicitly on the slowly varying synaptic gains *G*_SOM_ and *G*_PV_, but those gains evolve independently of the NMM. This one-way coupling limits what can be validated. Therefore, we probe the slow subsystem’s potential for validation only through instantaneous or delayed perturbations. This will give us first results that can then guide later refinement of the model. For this analysis, we consider the deterministic (*σ*_1_ = *σ*_2_ = 0) and perturbed slow subsystem, defined as follows:

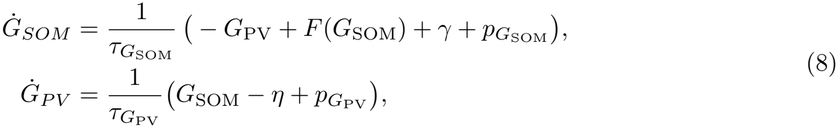

where 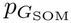 and 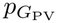 are constant perturbations. We do not assume a direct mapping between the sign of these terms and photoactivation or photoinhibition of a given interneuron population. Rather, we use them to explore how perturbations of each slow variable affect seizure duration and to compare the resulting trends with the experimental data in [30]. In each case, the duration of the perturbed seizure is compared with that of the unperturbed one. The perturbation amplitude is chosen small enough to leave the system in the oscillatory regime. For the delayed protocols, the delay is expressed as a fraction of the control seizure duration, matching the ratio between the experimental delays (0.5 *s*, 2 *s* and the mean delay of the “> 2 s” group) and the corresponding experimental control durations. For this analysis, we used the function *F* defined in (7), with *γ* = 50 and *η* = 29.

When the perturbation is applied at seizure onset, its effect depends on its sign (Fig. 9). Both positive 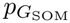 (Fig. 9**A**2) and negative 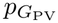 (Fig. 9**B**3) shorten the seizure, in qualitative agreement with the shortening observed experimentally for both interneuron types [30]. The effect grows monotonically with the amplitude. A negative 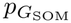 (Fig. 9**A**3) and a positive 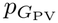 (Fig. 9**B**2) lengthen the seizure, again monotonically with the amplitude. In particular, as positive 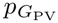 increases, seizure duration goes to infinity. These results follow from the geometry of the slow subsystem: a positive 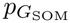 shifts the *G*_SOM_-nullcline upward, so the trajectory leaves the ictal region earlier, whereas a negative one shifts it downward and delays the exit. The perturbation 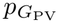 acts similarly through the *G*_PV_-nullcline 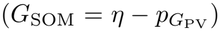: a negative value moves it to the right, which is equivalent to increasing *η* and therefore shortens the seizure (Fig. 7**A**), while a positive one moves it to the left and has the opposite effect. Experimentally, photo-inhibition has been tested only for PV+ interneurons, and no detectable effect on seizures was reported when it was applied at onset [30]. This behaviour is not reproduced by the model for any value of 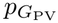. For SOM+, no photo-inhibition data exist, so the effect of a negative 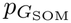 is a model prediction.

**Figure 9:**
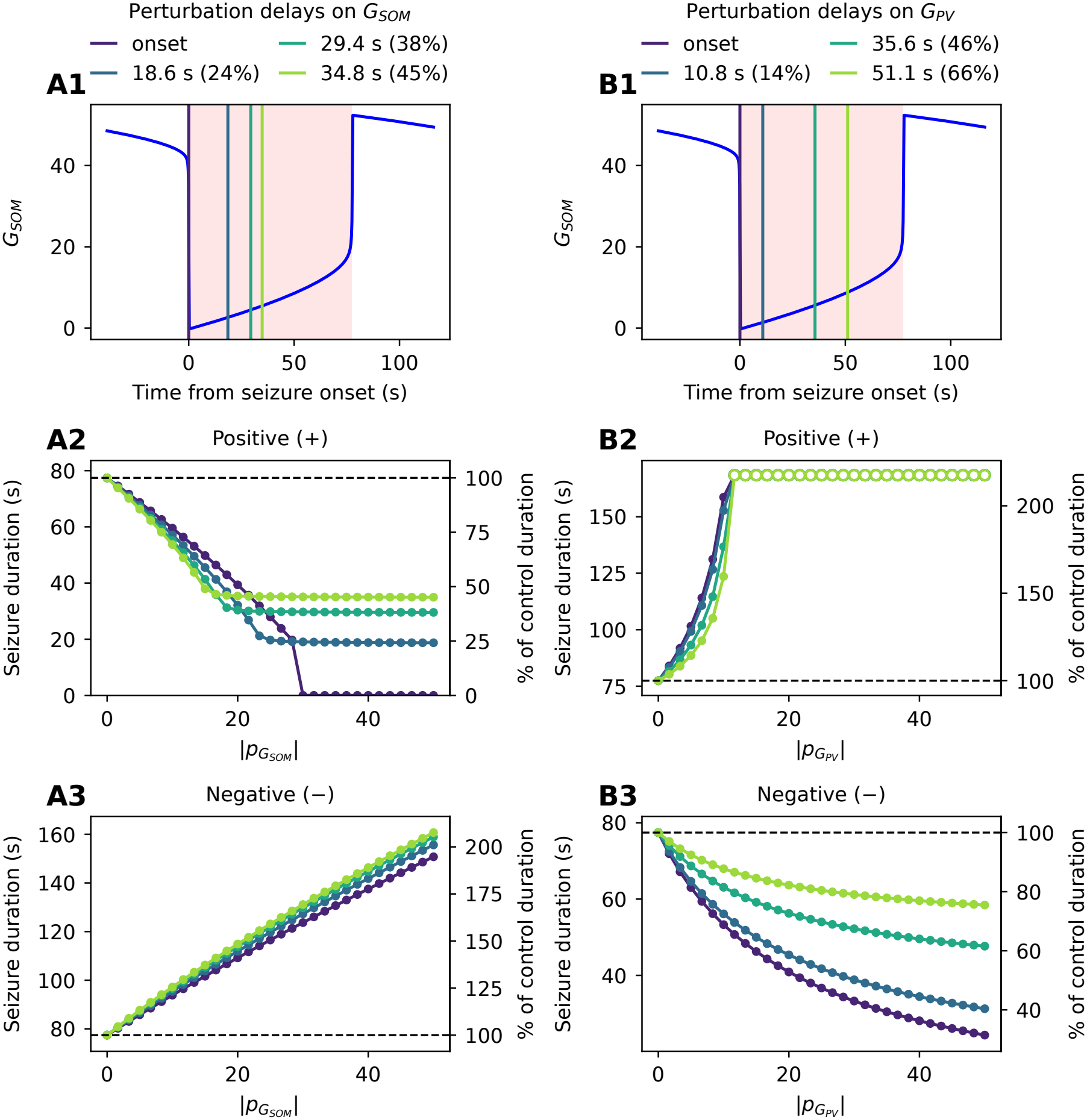
**A1.** Timing of the perturbations applied to the *G*_SOM_ equation. The delays are chosen to mimic those used in the experiments reported in [30] and are defined relative to the seizure duration in the absence of perturbations. **A2**. Seizure duration as a function of the positive perturbation amplitude 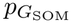, for the four different delays. The black dotted line indicates the seizure duration in the absence of perturbations. **A3**. Same as A2, for negative perturbation amplitudes. **B**. Same analysis for perturbations applied to the *G*_PV_ equation. In **B2**, open circles correspond to seizures that did not terminate within the simulation window. The vertical position is arbitrary.

When the perturbation is delayed, the two shortening perturbations behave differently. For negative 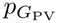, the effect weakens progressively with delay, and the seizure duration approaches that of the unperturbed seizure without ever exceeding it (Fig. 9**B**3). Positive 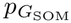 produces a richer response: at every delay, the duration deviates increasingly from the unperturbed value as the perturbation amplitude grows, up to a critical amplitude beyond which it settles on a plateau close to the delay. Therefore, the perturbation is strong enough to terminate the seizure as soon as it is applied (Fig. 9**A**2).

Neither trend matches the experiments for delays longer than 2 *s*. For SOM+, the experiments show no detectable effect, whereas the model still predicts a shortening of the seizure. For PV+, the data show lengthening, which the model cannot reproduce. This is expected, since a perturbation of fixed sign always acts in the same direction on the slow dynamics; delay can alter the magnitude of its effect but not its sign. The reversal of the PV+ role during the seizure therefore cannot be captured by perturbing the slow subsystem alone. We attribute this limitation to the fact that the slow subsystem evolves independently of the NMM variables, and hence is unable to represent a state-dependent effect of the stimulation.

The two lengthening perturbations are almost insensitive to the delay. For negative 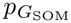 (Fig. 9**A**3), the duration increases approximately linearly with the amplitude for all delays. The perturbation lowers the bottom fold of the *G*_SOM_-nullcline by 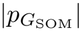. Therefore, *G*_PV_ must travel an additional distance of about 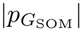 before the trajectory leaves the ictal region, regardless of the time at which the perturbation is applied. For positive 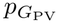 (Fig. 9**B**2), the duration increases slowly and then diverges at a critical amplitude *p*^∗^ = *η* − *η*_1_ (≈ 11.7 for *η* = 29). For 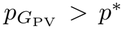, the equilibrium 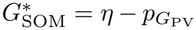 lies on the left branch of the nullcline and is stable. Therefore, the seizure does not terminate. This threshold depends only on the position of the equilibrium, so the delay has no effect.

## 4 Discussion

In this work, we extended the NMM of Wendling et al. [7] with a slow subsystem accounting for the time evolution of the synaptic gains of PV+ and SOM+ interneurons. Its formulation was guided by the dynamical regimes of the original NMM in the (*G*_SOM_, *G*_PV_) space, which have been associated with interictal, ictal and resting-like activity. The extended model produces spontaneous transitions to and from ictal activity, in which a rapid drop in SOM+ synaptic gain emerges as a candidate mechanism for seizure onset while PV+ synaptic gain controls the appearance of the LVFO. The proposed transition from interictal spiking to seizures is qualitatively consistent with observations in [6], which suggest that extracellular GABA transients decrease over successive interictal discharges preceding a seizure. This supports the idea that a failure of GABAergic inhibition accompanies the transition. The comparison is nevertheless qualitative since the experimental measurements of extracellular GABA do not isolate SOM interneurons, and our model does not explicitly reproduce the progressive decline over successive discharges. Finally, the slow-subsystem parameters have distinct effects on seizure dynamics: 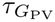 scales both ictal and interictal phases equally and so sets the overall timescale of the cycle (and, through *ε*, the width of the canard window), whereas *η* redistributes time between them — controlling the fraction of the cycle spent in the ictal state — and sets the excitability of the slow dynamics near the canard threshold.

We used the slow subsystem to investigate how seizure duration changes when its variables are perturbed at onset or after a delay. We compared the resulting trends with the closed-loop optogenetic experiments of [30]. Perturbations applied at seizure onset shorten or lengthen the seizure depending on their sign, but this shortening is in itself only a weak validation of the model, since the geometry of the slow subsystem already predicts it. Delayed perturbations constitute a more stringent test: they probe whether the effect of stimulation can change as the seizure progresses. The model cannot reproduce such a change because a perturbation of fixed sign acts in the same direction regardless of when it is applied, so neither the loss of effect observed for SOM+ activation nor the reversal of effect reported for PV+ activation is captured. This negative result is informative, suggesting that reproducing these effects requires slow variables that depend on the state of the neural mass, which motivates the feedback extension discussed below.

As in the Epileptor [8] and in other slow-fast models [10, 31, 55], seizures here emerge from slow variables driving a fast subsystem across a bifurcation. Indeed, our contribution is not a new mechanism of transition, but the association of each slow variable with the inhibitory strength of a specific interneuron population. This ties the model to experimental constraints while suggesting a natural extension of the seminal model of epileptic activity — phenomenological as yet, but guided by the dynamics of the original.

Exploration of the original NMM unveiled that the high-frequency region of the frequency map lies at *G*_SOM_ < 0. This region has received little attention, possibly because a negative gain is hard to interpret biologically. We note that its location in the (*G*_SOM_, *G*_PV_) plane may depend on our choice of the other model parameters. A different parameter set could shift it to non-negative values of *G*_SOM_. One possible interpretation we propose for the negative gain is that it represents a switch of GABA action from hyperpolarizing to depolarizing, following chloride accumulation in pyramidal neurons [23, 24, 56, 57]. Indeed, in the model, changing the sign of a synaptic gain reverses the contribution of the population, which is consistent with this phenomenon. This should be further explored in the future.

In our formulation, the excitability of the model is controlled by a single parameter *η* that determines whether the model rests at background activity, cycles through seizures, or sits close to a Hopf point where noise can trigger them. In this last case, *η* − *η*_2_ can be seen as a distance to the critical transition and, therefore, as a measure of how easily noise can trigger a seizure, in line with the view of seizures as critical transitions [31]. Although we do not assign *η* a specific biological meaning, it can serve as an interface through which a slow modulation, for example, circadian modulation, shifts the system’s distance to the bifurcation, hence to seizure.

This work has several limitations. First, the slow subsystem remains purely phenomenological and was not constrained by experimental data. Second, the coupling between the fast and slow subsystems is currently unidirectional, with the slow variables modulating the neural mass dynamics but receiving no feedback from them. This limits the validation of the model. In particular, the effect of a perturbation of the slow subsystem cannot depend on the state of the neural mass, which explains why the model cannot reproduce the interneuron-specific, time-dependent effects reported experimentally in [30]. Introducing feedback from the neural mass to the slow subsystem is a natural next step to address this, as it would allow the effect of a perturbation to depend on the state of the system, as observed experimentally [30, 31].

A natural next step is to use the present phenomenological framework as a starting point for deriving biologically grounded equations for the dynamics of *G*_SOM_ and *G*_PV_. One promising candidate, suggested by our results, is GABA depolarization driven by intracellular chloride accumulation [23, 24, 56, 57]. Such a mechanism would also allow us to validate the model against experimental data. A second extension is to include the NDNF+ and VIP inhibitory populations [40,58]. Recent work shows that NDNF+ cells can be master regulators of cortical microcircuits and, in the context of epilepsy, have a strong inhibitory action [59, 60]. This makes them particularly interesting to incorporate into our model. Modeling this population will require an inhibitory term that operates on a timescale slower than both, PV+ and SOM+ interneurons. A third extension is to take into account key regulators of cortical excitability, namely the neuromodulators [61, 62].

## Acknowledgement

This work was supported by the Wellcome Trust (212285/Z/18/Z).

